# A telomere-to-telomere genome of the African Trypanosome provides insight into the small chromosomes critical for antigenic variation

**DOI:** 10.64898/2026.12.11.773167

**Authors:** Jaclyn E. Smith, Monica R. Mugnier, David Serre

## Abstract

Pathogen immune evasion is critical to parasite survival. Many pathogens, particularly those which specialize in antigenic variation, dedicate a large portion of their genome to antigen-encoding genes. The parasite, *Trypanosoma brucei*, has an extensive repertoire of antigens and numerous antigen expression sites, but these have never been fully characterized in a single parasite strain due to their proximity to extensive genomic repeats. Here, we present a complete, telomere-to-telomere genome assembly of the African Trypanosome. We define the 22 megabase chromosomes, 9 intermediate chromosomes, and 60 minichromosomes, revealing the contents of these small chromosomes dedicated to immune evasion. Further, we show that the retroposon *ingi*, a LINE-like element, is structurally associated with the small chromosomes which contain antigen expression sites. Overall, these results define, for the first time, the full spectrum of antigen genes encoded by a single *T. brucei* parasite and provide a crucial foundational resource for future studies of antigen evolution.

## Introduction

Immune evasion is critical for pathogen survival. One strategy employed by numerous pathogens, particularly those unable to effectively avoid detection by the host immune system, is antigenic variation. Those pathogens strategically display a host-exposed antigen which is “switched,” providing temporary immune escape. One of the most complex examples of antigenic variation is found in the protozoan parasite *Trypanosoma brucei*, the causative agent of African Sleeping sickness. These parasites never enter host cells but rather remain extracellular in the bloodstream and extravascular spaces within tissues^1^ and are therefore always exposed to the host immune system. In the mammalian host, a single highly immunogenic Variant Surface Glycoprotein (VSG), chosen from a large genomic reservoir of antigen-encoding genes, is expressed on the surface of the parasite, with approximately 10^7^ copies covering the cell membrane. As this is the primary means of immune evasion for the pathogen, *T. brucei* devotes a substantial portion of its genome to antigen-encoding genes and contains a sophisticated expression system for ensuring selective monogenic antigen expression.

The active VSG is expressed from a bloodstream expression site (BES)^2,3^, a polycistronic transcription unit from which the active VSG is expressed. Each BES begins with a RNA polymerase I promoter^3,4^, allowing extremely high levels of transcription, followed by a common set of Expression Site Associated Genes (ESAGs), and a distal VSG located after a long AT-rich 70bp repeat and preceding the telomere sequence^2,5^. The *T. brucei* genome contains 15-20 expression sites^6^, with only one actively transcribed at a time. *T. brucei* can switch the expressed VSG through two main mechanisms^7^. Parasites can transcriptionally switch, activating transcription of a new BES from the set of silent ones or they can undergo gene conversion, using DNA rearrangements to replace the VSG within the active BES with another VSG encoded elsewhere in the genome. Aside from VSGs located in the expression sites, parasites encode thousands of VSGs within large arrays in the subtelomeres of the megabase chromosomes and within numerous small chromosomes primarily dedicated to antigenic variation^8,9^. Due to their complex nature and high sequence homology, these small chromosomes have never been fully sequenced, and the full complement of bloodstream expression sites is unknown for all but one strain^2^ of *T. brucei*.

The genome organization of *T. brucei* is highly complex^10,11^. There are 11 pairs of megabase chromosomes with long haploid arrays of VSGs surrounding a syntenic diploid core of non-antigen genes^8,12^. The VSG repertoire of each strain is distinct. The VSGnomes of *T. brucei* strains TREU927 and Lister427 have been previously described, but no such characterization of EATRO1125, a pleiomorphic strain capable of producing a chronic infection in mice, has been performed. In addition to these megabase chromosomes, the genome contains numerous small chromosomes that vary in copy number and size between strains^10^. These smaller chromosomes have historically been divided into two groups based on their size, the intermediate chromosomes (∼200kb and larger) and the minichromosomes (30-150kb), rather than structure or function.

Efforts to map the smaller chromosomes have been undertaken^11^. One intermediate chromosome has been partially sequenced^5^, revealing that it contained a bloodstream expression site. It was hypothesized that this may have arisen from a broken megabase chromosome^5^. A few partial restriction maps of intermediate chromosomes have also been generated^11^ but do not provide insight into the genic contents. They remain largely mysterious.

On the other hand, the minichromosomes appear to contain a large set of telomere-adjacent intact VSGs. These VSGs are preferentially selected during gene conversion in early switch events from *in vivo* infections^13,14^ or after experimentally inducing double strand breaks^15^. Restriction enzyme maps^11^ suggest that minichromosomes primarily consist of a central 177bp repeat core, which is inverted around a central point, and contain few protein-coding genes aside from an intact VSG at the telomeric end^16^. The contents aside from the VSGs, if there are any, are unclear, but there are reports of the presence of *ingi*^17^, the retroposon^18^ found inserted amongst the VSG subtelomeric arrays^19,20^ and an rDNA promoter^17,21^. While no full-length minichromosomal sequences have yet been identified, assembly of minichromosomal VSG genes^9^ revealed remarkable plasticity between isolates of the same strain, indicating that they may help shuffle the VSG repertoire and likely undergo frequent recombination (although the overall karyotype appears stable^17^).

Here, we report the first telomere-to-telomere assembly of the African Trypanosome, *Trypanosoma brucei.* We assembled a fully phased set of the megabase chromosomes, 9 intermediate chromosomes and 60 minichromosomes, identifying a total of 24 full length bloodstream expression sites. This comprehensive assembly allowed us to assess switch mechanisms in a previously published single-cell dataset^22^, corroborating previous reports of VSG and expression site suppression during fly-preadaptation^23^ and a possible bias in switch mechanism based upon the parasites’ niche. Careful inspection of the smaller chromosomes reveals three distinct classes of chromosomes, with clear structural distinctions between each group. One of these groups, those containing expression sites built around a transposable element, *ingi*, directly adjacent to a core 177 repeat, implicate a transposase-based origin to these chromosomes. These findings reveal, for the first time, the complete structural landscape of the *T. brucei* VSGnome.

## Results

### Assembly of the EATRO1125 *T. brucei* genome

We sequenced the genome of the EATRO1125 strain of *T. brucei brucei*, a pleiomorphic strain which has retained its quorum sensing ability^24^ and produces a chronic infection in mice^22,25^. Briefly, we extracted DNA from cultured EATRO1125 90-13 parasites and generated 342,292 ultra-long DNA sequences using Oxford Nanopore Technology (with an N50 of 64.8kb and a total of 9.81 Gb sequenced, corresponding to an approximate expected coverage of >100). We then used these reads to assemble the EATRO1125 genome, producing 82 full-length telomere-to-telomere contigs. An additional nine contigs were later scaffolded based upon partially assembled contigs and overlapping reads spanning multiple contigs (see Materials & Methods). Twenty-two contigs corresponded to the 11 pairs of megabase chromosomes, 9 to intermediate chromosomes, and 60 to minichromosomes (Figure 1). All remaining contigs were identified as circular extrachromosomal DNA^26^, maxicircles, or minicircles via BLAST.

**Figure 1.**
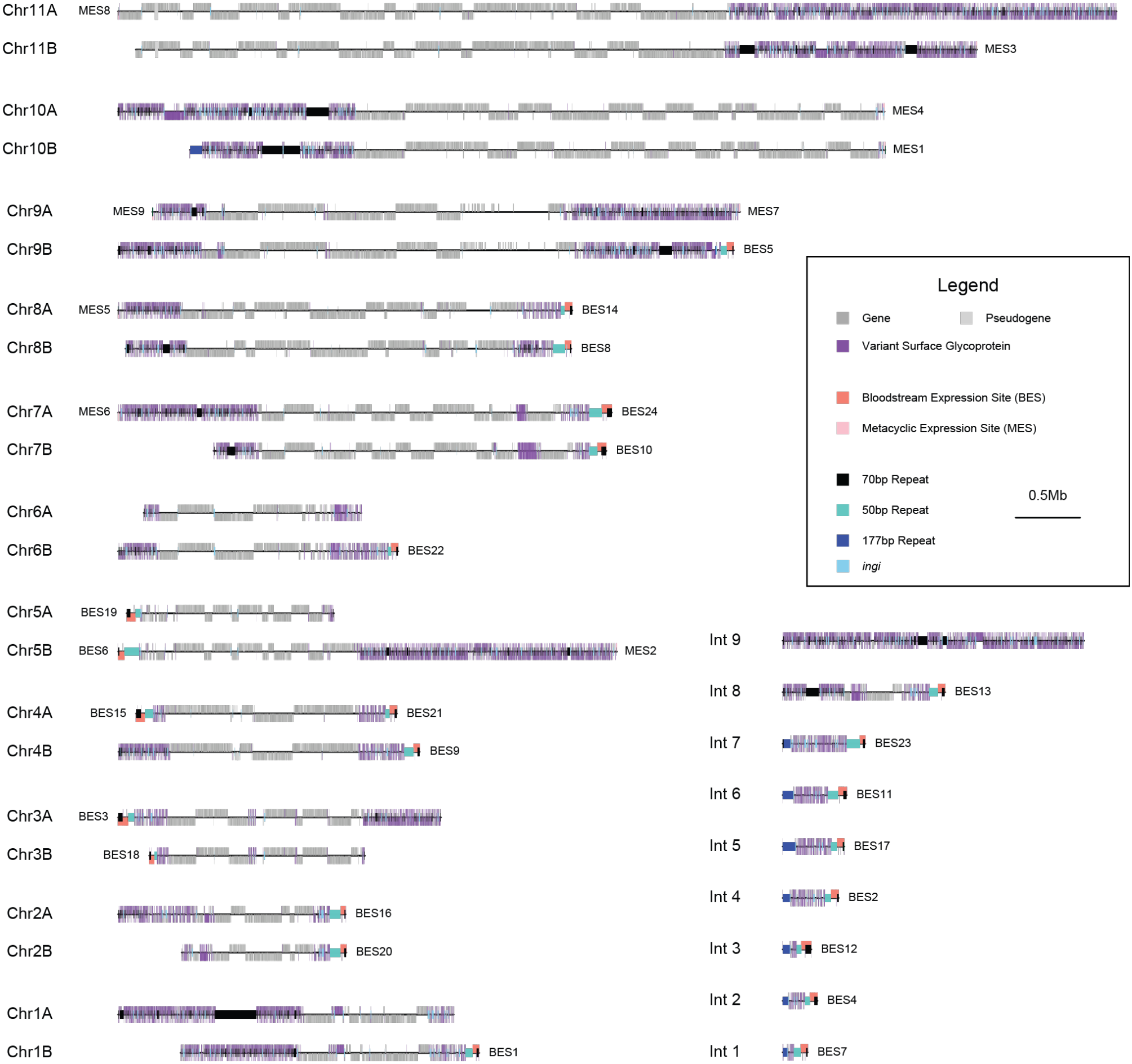
The megabase and intermediate chromosomes of EATRO1125. A schematic of the phased, telomere-to-telomere assembly of the EATRO1125 genome. The bloodstream and metacyclic expression sites are denoted on chromosome ends where present. Genes and VSG-encoding genes are offset from the chromosome to denote their open reading frame direction. Repetitive elements and the retroposon *ingi* are also identified.

To validate the assembly and determine the ploidy of the identified chromosomes, we generated high coverage Illumina whole genome sequencing data. K-mer analysis revealed an approximate haploid coverage of 56X and ∼96% of the reads mapped to the genome (Supp. Figure 1A). The median sequence coverage depth across each megabase and intermediate chromosomes was very similar suggesting haploid assembly of every megabase chromosome (e.g. chromosome 1A and 1B are assembled separately) and that the intermediate chromosome are haploid (Supp. Figure 1B). We assessed genome completeness using BUSCO^27^. 98.1% of the BUSCO genes were identified, with 98.9% of those present twice, further supporting our fully phased assembly.

The sequences of the megabase chromosomes appears similar in structure to previous assemblies of TREU927^8^ and Lister427^12^. In particular, aside from the long subtelomeric regions containing mostly fragmented VSGs, the central DNA sequences were similar and contained the same protein-coding genes. In many subtelomeric arrays we observed the presence of extremely long stretches of 70bp repeats, identical to, but at least 7X longer than, those typically found in BESs, including one of approximately 300kb in length on Chromosome 1A and another of 285kb in length on Chromosome 10B.

In addition, we noted the presence of a 177 bp repeat at the telomeric end of Chromosome 10B. The 177bp repeat is a hallmark of the *T. brucei* minichromosomes, although it has occasionally been detected in megabase chromosomes^11,28^. Interestingly, Chromosome 10B is the only region where we observe substantial presence of this repeat, and this region has the structure of a minichromosome with a single VSG at each end flanking the 177bp repeat core (including its telomere that is now an internal telomeric repeat) (Supp. Figure 1C). This is supported by numerous reads covering this junction and does not appear to be an assembly error (Supp. Figure 1D). There is an additional 177 bp region within chromosome 9B which will be discussed below.

### Assembly of the bloodstream expression sites

The initial genome assembly contained 21 bloodstream expression sites, but the high sequence homology of the sites led to inaccurate reconstructions and substitutions of the VSG at the telomeric end during previous assembly attempts. We therefore developed a specific bioinformatic tool, ES-seq-id, to isolate nanopore reads that span a full-length expression site and construct BES consensus sequences. Briefly, we first identified and trimmed reads containing full-length BES sequences based upon the presence of a promoter and a telomeric repeat. We clustered BES sequences based upon the VSG-containing sequence located between the 70bp repeat and the telomere (see Materials & Methods for details). Using this approach, we identified a total of 23 VSG groups (one VSG, VSG-211, is identical on two BESs and these were manually separated to make 24 groups) for a total of 24 BESs (Figure 2). These reads were then used to generate consensus sequences for all expression sites. Each expression site was supported by at least 10 full-length reads and all reads containing BESs were assigned to one of the clusters. We also used this process to identify nine metacyclic expression sites.

**Figure 2.**
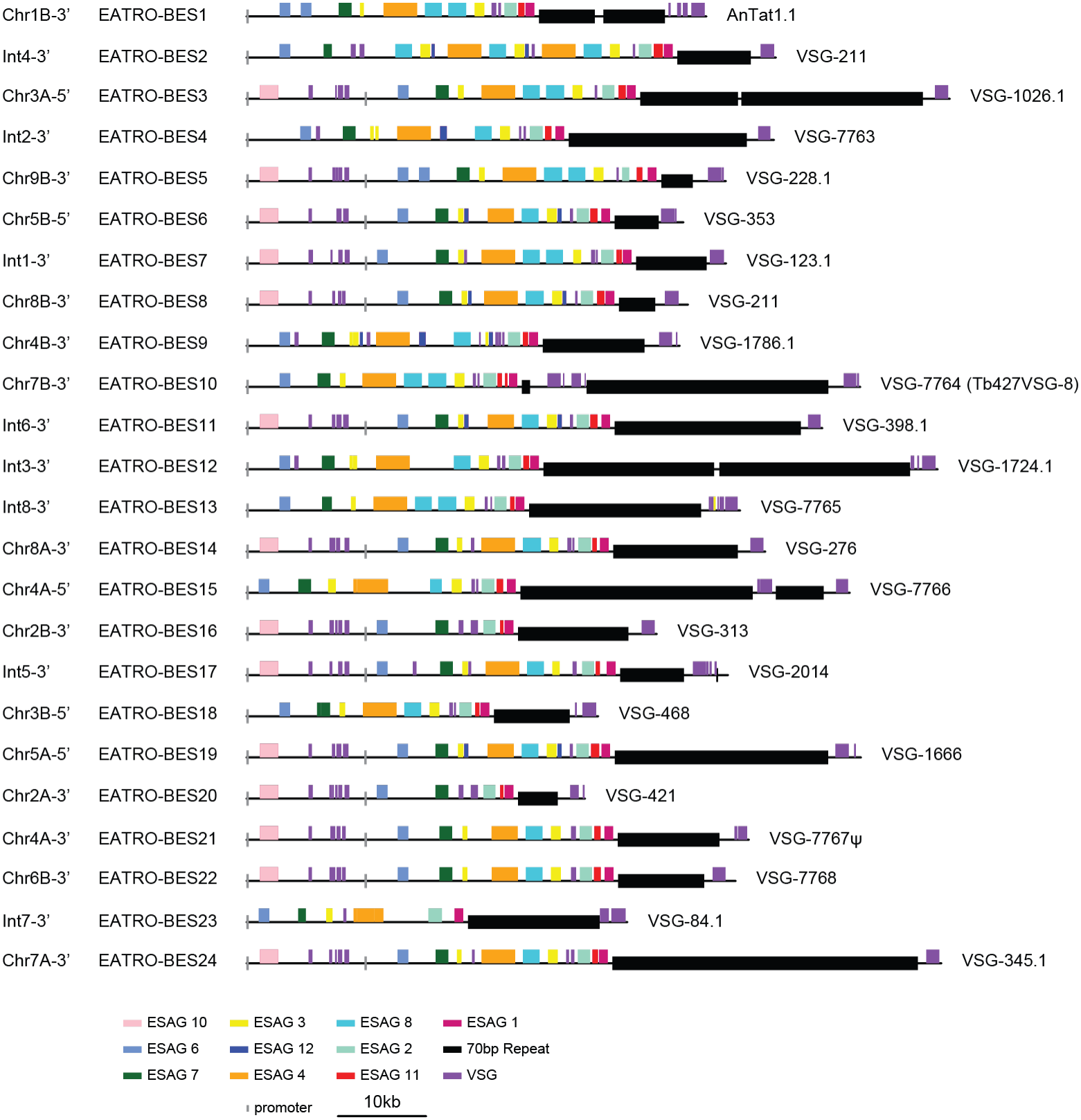
The bloodstream expression sites of EATRO1125. A schematic of the bloodstream expression sites. The chromosomal location and BES name are at left. The promoter, expression site associated genes, 70bp repeat, and VSG are shown as colored blocks. All VSGs are intact except for VSG-7767ψ in EATRO-BES21.

Thanks to the ultralong reads, we were able to assign each of the 24 expression sites to the telomeric end of a megabase chromosome (n=16) or of an intermediate chromosome (n= 8), see Table 1. All BESs have the same canonical structure, with a promoter, a standard set of expression site associate genes (ESAGs) with variations in copy number, a long 70bp repeat and a terminal VSG. There is an intact VSG at the telomeric end of all but one BES, and thus there are 22 unique intact BES-associated VSGs. Most of the BESs which are located at the same chromosomal ends of homologous chromosomes have distinct DNA sequences. One exception are the BES sequences on Chromosome 2 (EATRO-BES16 & EATRO-BES20) which are 99% identical via BLAST with an apparent recombination within the 70bp repeats yielding two distinct terminal VSGs, suggesting that one of these expression sites might have arisen from a recent duplication. Interestingly, another set of expression sites on distinct chromosomes (EATRO-BES2 on Int4 and EATRO-BES8 on Chr8) house the same VSG, VSG-211. These observations support the hypothesis that VSGs at telomere ends may be flexibly interchanged via recombination within the 70bp repeats which are present occur upstream of almost all VSGs throughout the genome^8^, although the full scope of this movement outside of the active expression site is unknown.

**Table 1.**
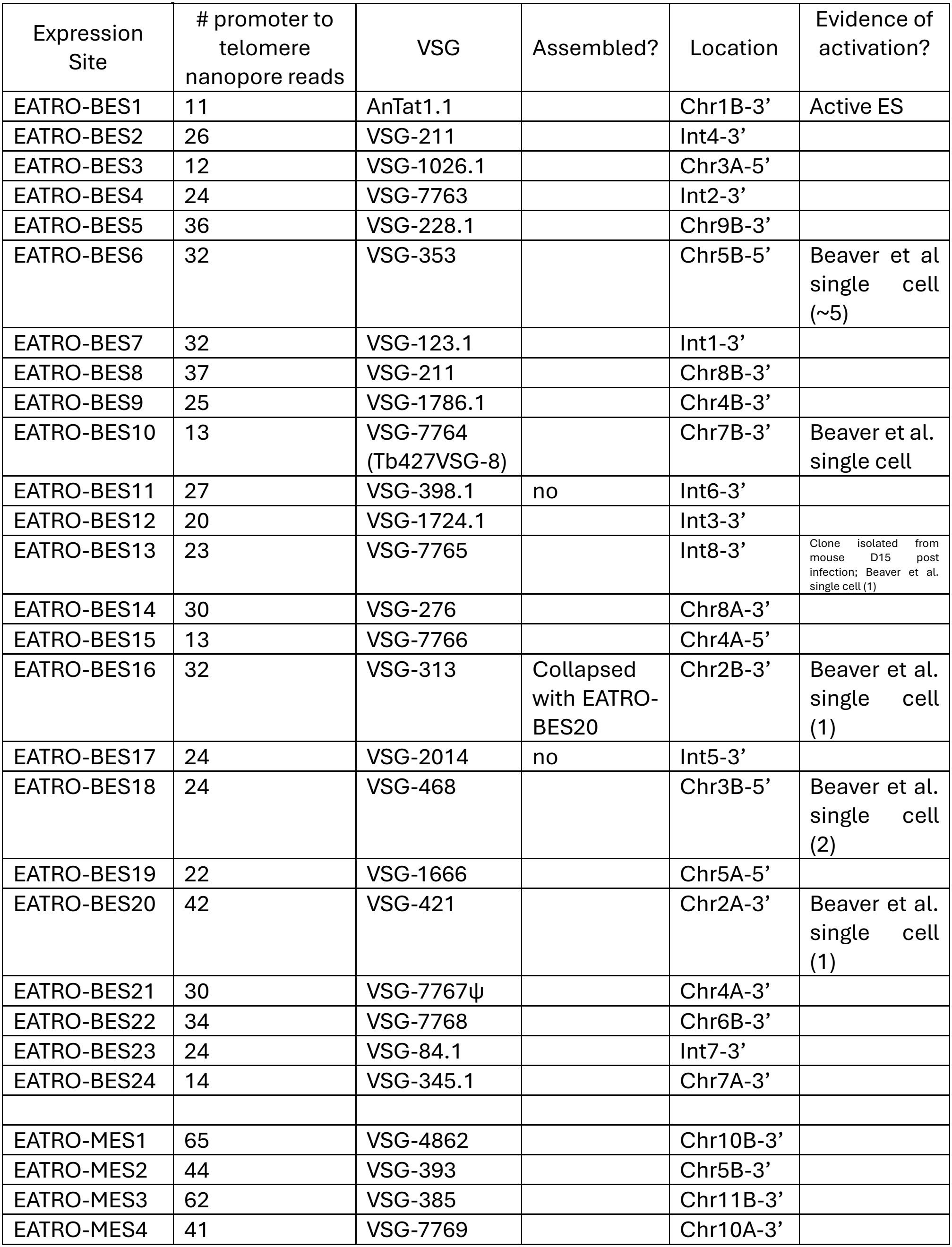
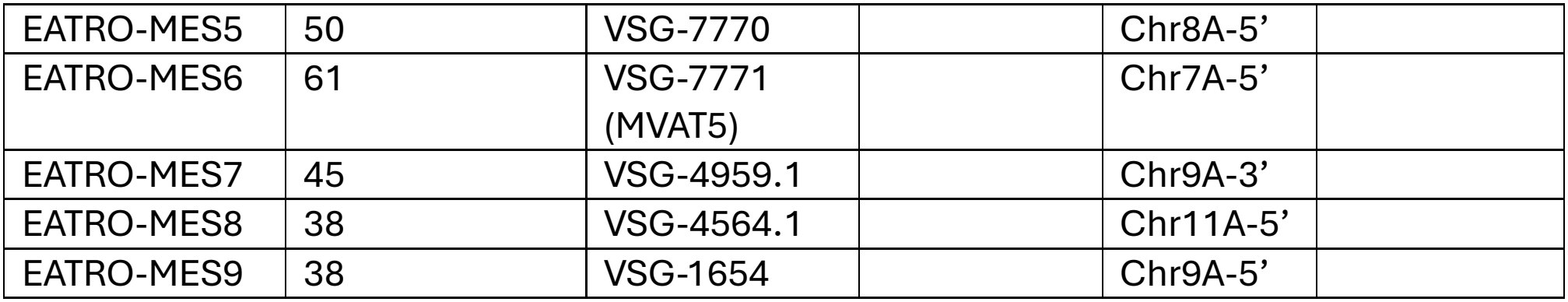
The expression sites of EATRO1125.

We then compared these expression sites from the EATRO1125 strain to those found in Lister427 parasites^2^. Both strains were derived from different wild animals collected about 5 years apart in Uganda in the 1960s and their passage history is unclear^29–31^. Phylogenetic analysis revealed that the BES sequences of the two strains are quite divergent: only five expression sites out of the 14 identified for Lister427 appeared highly similar to an EATRO BES (Supp. Figure 2). The remaining expression sites have no obvious ortholog between strains. Even among conserved BESs, the VSGs are usually different in Lister and EATRO parasites, with the notable exception of EATRO-BES10 & ListerBES14 that house an identical VSG in both strains (VSG-7763/Tb427VSG-8). Apparently, these particular expression sites have not undergone significant changes and, these parasites likely underwent genetic exchange or had a common ancestor.

### Single cell SMRT sequencing suggests that the VSG switch mechanism and the parasites’ developmental status vary by niche

*T. brucei* can switch their VSG either by 1) activating the transcription of a new BES or 2) undergoing gene conversion and replacing the VSG within the active BES^32^. Previous investigations into VSG switch mechanisms *in vivo* yielded conflicting results but were limited by relatively small sample sizes^14,33^. We hypothesized that a more comprehensive characterization of switch mechanisms *in vivo* using a high-throughput approach might reveal patterns of VSG switching associated with different host environments. Further, bulk RNA measurements suggest stumpy parasites, those which have undergone the irreversible developmental transition to the fly-transmissible form, express low levels of VSG and suppress the active expression site^23^. A careful characterization of VSG expression within each parasite will allow us to determine if this phenomenon is uniform across all stumpy parasites and if there are mechanistic switch patterns associated with stumpy formation.

To that end, Beaver et al.^22^ used the SL-Smart-seq3xpress platform to perform single cell sequencing on parasites isolated from blood(n=238, 92), lung(n=123, 67), heart(n=162, 156), and fat(n=227, 151) on day 14 post infection with EATRO1125 parasites from two mice (Figure 3A) and showed that all of the isolated parasites had switched from AnTat1.1. However, the lack of robust BES sequences for EATRO1125 parasites prevented them from characterizing the mechanism responsible for the VSG switch. We remapped these sequencing reads to the new genome assembly and confirmed the VSG identified by Beaver et al in 95% of the cells. Additionally, we identified the active expression site with uniquely mapping, expression site-specific reads. We identified 7 different expression sites activated by the parasites (Table 1). Finally, we identified RNA expression patterns for each cell. We counted only uniquely mapping reads within the core genome by mapping reads to the complete genome with all but one of each core gene masked. This retained all VSG and expression sites sequences for accurate read assignment and ensured the VSG-specific reads were not systematically mis-mapped to the core genome, which could bias certain cells by their expressed VSG.

**Figure 3.**
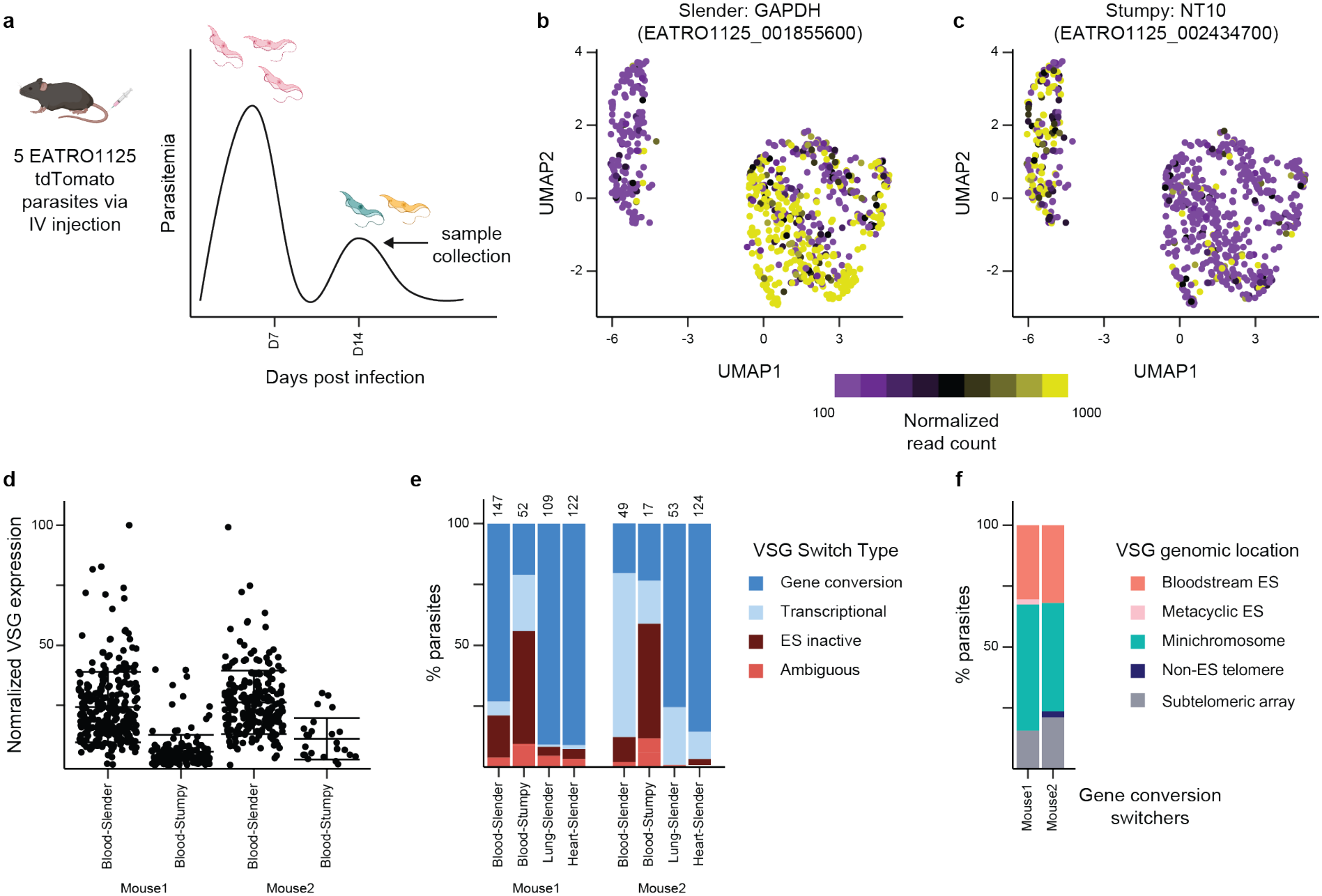
Parasite VSG switch mechanisms vary by host niche. A) A schematic of the infection from Beaver et al^22^. Parasites initially express the VSG AnTat1.1, but switch in the parasites isolated on D14 post infection. B) A UMAP with the slender marker gene GAPDH expression level shown for each cell. C) A UMAP with the stumpy marker gene NT10 expression level shown for each cell. D) A dot plot showing the normalized expression level of the active VSG identified in each cell. Only the bloodstream parasites are shown. E) A stacked bar graph showing the switch mechanism undergone by each parasite. The total number of parasites from each tissue and developmental stage are on top of the bars. If there were multiple ES or multiple VSGs expressed, parasites were denoted as ambiguous. F) The location within the genome of the VSG selected for each gene conversion switch.

The fat samples were removed from the analysis as cells from the two mice did not cluster together within the UMAP representing their expression patterns. A UMAP of the remaining samples reveals two main groups, which correlated with stumpy and slender parasites based upon marker genes (Slender marker - GAPDH: EATRO1125_001855600/Tb927.6.4280 & Stumpy marker – NT10: EATRO1125_002434700/Tb927.9.7470) from Briggs et al^34^ (Figure 3B & 3C). Most of the blood-resident parasites were stumpy (62%) with very few present in the tissue spaces (6.9% lung, 1.2% heart). Of those stumpy cells, many did not have a detectable expression site, but cells with less sequencing depth also tended to lack a detectable ES. Thus, we removed 150 cells with less than 50 thousand mapped reads. From cells with sufficient sequencing depth, most of the parasites without an identifiable expression site are stumpy. (44% of the stumpy vs 5.1% of slender parasites). Similarly, stumpy parasites appear to contain fewer VSG transcripts than the slender parasites (4.3X fold reduction in m1, 2.37X fold reduction in m2) (Figure 3D).

To determine the switch mechanism used by each parasite, we examined the expression site and active VSG pairs from each cell and categorized it as transcriptional switching if the pair matched the BES assembly(n=115), as gene conversion if EATRO-BES1 was still active(n=490), no detected expression site(n=200), or ambiguous if there were multiple ESs or VSGs identified as these could be multi-expressors or doublets(n=18) (Figure 3E). There were no parasites which had an identified VSG different than the one within the newly selected expression sites validating our BES identification. Overall, parasites predominantly switched by gene conversion (∼54%), although transcriptionally switched parasites were identified in both mice. Interestingly, the same transcriptional switch event predominates among the parasites in both mice suggesting it, or its resident VSG, VSG-7764, might be particularly fit. Since the bloodstream has both stumpy and slender cells, we can directly compare switch types within parasites at distinct developmental states. Interestingly, the proportion of gene conversion to transcriptional switching was not the same between the two developmental states. We hypothesize that stumpy parasites may have formed when the overall population had a different proportion of switch types than what was detected in the slender population at the conclusion of this experiment, but it is also possible that certain parasites are more likely to become stumpy than others. It appears that both mice contain a similar proportion of gene conversion and transcriptional switchers that are stumpy, although small sample size limits our interpretation of this result.

Finally, we were able to determine the genomic location of the VSGs used for gene conversion (Figure 3F). Telomere-adjacent VSGs make up the majority of the selected VSGs (238/282, 131/166), with many sourced from expression sites (86/282, 53/166) and from minichromosomes (146/282, 74/166). Indeed, 13/22 intact BES-associated VSGs and 16/65 intact minichromosomal VSGs were expressed within a single mouse (5/22 BES & 10/65 minichromosomes for the less diverse mouse) indicating that a significant portion of the repertoire of intact VSGs, particularly those near telomeres, had been exposed to the host by the second week of parasitemia.

### Expression site-containing small chromosomes are associated with the retroposon *ingi* and structurally distinct from the small chromosomes which only store VSGs

Small chromosomes in *T. brucei* appear to be strain-specific^35^ but were poorly understood due to the lack of full-length sequences available. Our analyses revealed three main types of small chromosomes and we propose to categorize them based upon structural similarities in addition to size: the subtelomeric array-like chromosomes, the VSG-ended chromosomes, and the *ingi*-associated chromosomes (Figure 4A).

**Figure 4.**
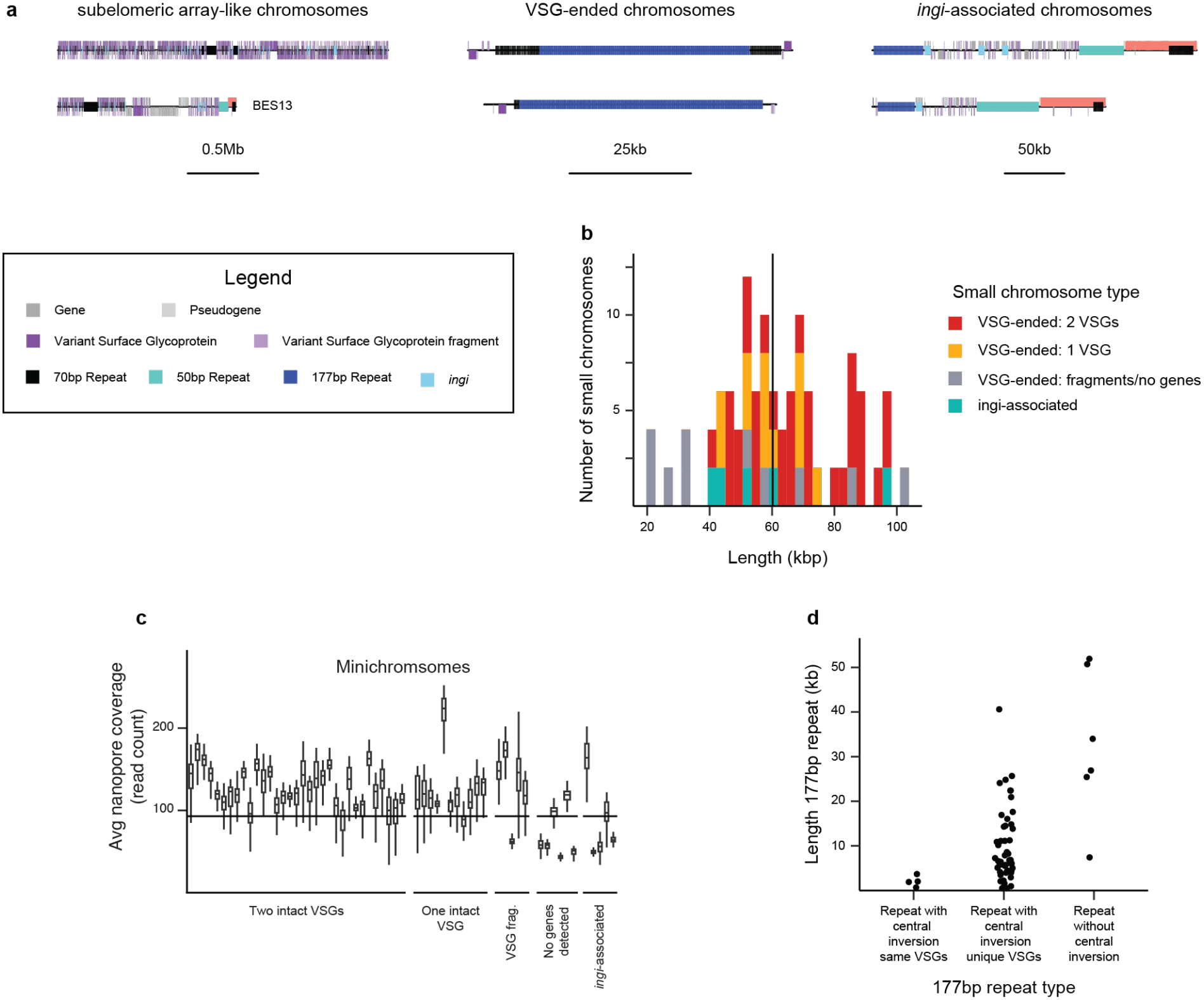
The small chromosomes of *Trypanosoma brucei* have 3 distinct structures. A) A schematic of the small chromosomes of EATRO1125 with 3 structural categories: 1) subtelomeric array-like chromosomes, VSG-ended chromosomes, and *ingi*-associated chromosomes. Each chromosome type has a different scale bar. B) A histogram of the lengths of the minichromosomes. C) A box-and-whisker plot showing the ultralong nanopore coverage across the minichromosomes. D) A scatter plot showing the length difference between the 177bp repeat on each side of an inversion point, if, present within a chromosome. The full-length of the repeat for the chromosomes without a 177bp repeat inversion point are depicted at right.

The first group, subtelomeric array-like chromosomes, consists of the longest two intermediate chromosomes (Int8 and Int9). These chromosomes do not have the 177bp repeat core found in the other small chromosomes. Both of these chromosomes appear to have the typical structure of the subtelomeric VSG arrays found on megabase chromosomes with intermediate 8 housing an expression site (EATRO-BES13). While intermediate 9 appears to harbor exclusively VSG arrays, there appear to be some non-antigenic variation genes present on intermediate 8. If these chromosomes did originate from the fracture of a subtelomeric array originally present on a core chromosome, as previously hypothesized^5^, the haploid nature of these regions prevented us from easily identifying an origin for these chromosomes.

The second group of VSG-ended chromosomes, traditionally identified as the minichromosomes, are much shorter in size (avg = 62.8kb, cited range is 50-150 kb^11^) than the intermediate chromosomes (Figure 4B). These chromosomes all contain a central 177bp core and are flanked by 70bp repeats^28^ with a telomere-adjacent VSG. The most common form is a dual-ended chromosome with a VSG at each end (n=33), but some encode just one VSG(n=13), and others have degenerate VSG fragments or no identifiable genes (n = 10). Consistent with previous reports^9,16^, most of the terminal VSGs are intact (88%). Interestingly, all of the VSGs have their open reading frame oriented towards the telomere, suggesting their direction is maintained during the formation of these minichromosomes. The orientation of the upstream 177bp repeat is also consistent among all the VSGs. Interestingly, a few minichromosomes contain the same VSG on each end, oriented in opposite directions. The 177bp core of those minichromosomes is symmetric around a central inversion point (Figure 4D). Other minichromosomes have 177 bp repeats of different lengths on each side of the inversion point, leaving an asymmetry. This provides circumstantial evidence to support the hypothesis of cruciform extrusion and hairpin replication proposed by Wickstead et al^11^.

The third and final group, the *ingi*-associated chromosomes, are also built around a 177bp repeat region, but, uniquely, contain an *ingi* retroposon immediately neighboring the 177bp repeat (n=12, Figure 4A). *ingi* is a 5.2kb retroposon which is similar to the mammalian LINE^18^. It encodes an open reading frame with endonuclease, reverse transcriptase, and DNA binding domains^36^, although many of them are degenerate^37^. Transcripts from these genes are known to be expressed but are not spliced^38^, and their function, if any, is unknown. An *ingi* retroposon is situated at the same position directly adjacent to the 177 bp repeat within every chromosome of this category. Seven intermediate sized chromosomes display this structure and all contain distinct expression sites on the side with the retroposon. In addition, 5 minichromosomes also share the same central core structure but without an expression site. In all but one BES-containing and one short *ingi*-associated chromosome, the *ingi* retroposon is inverted, which disrupts the open reading frame such that only the reverse transcriptase and DNA binding domains of the full-length *ingi* are correctly encoded. The other two with intact *ingi* insertions do not code for the entire INGI protein, but the one found in Intermediate 7 encodes for all three domains. Interestingly, Intermediate 7 is also the only chromosome to house a VSG at the non-*ingi* distal end (the remainder are devoid of VSGs outside of the expression site).

Other apparent open reading frames are found within these chromosomes before the 50bp repeats which are upstream of every expression site. These predicted genes appear to be additional copies of *ingi*, uncharacterized hypothetical proteins, and retrotransposon hot spot (RHS) proteins. Finally, many of the small *ingi*-associated chromosomes were identified with low read coverage (Figure 4C). Three of the five short chromosomes have a read coverage of about half that of a typical short chromosome, suggesting they may not be present in all of the cells sequenced. Thus, it is plausible these chromosomes are not always inherited or maintained in all parasites.

Finally, we also noted the presence of a stretch of 177bp repeat (∼5kb) within Chromosome 9B that is followed by a full length *ingi* which does not code for a functional INGI protein, 30kb of intervening sequence similar to the *ingi*-associated chromosomes, and the 50bp repeat preceding EATRO-BES5. This chromosomal segment appears related to the BES-containing small chromosomes and is the only BES on the megabase chromosomes with this structure.

It is noteworthy that not all minichromosomes are built around an inverted palindrome of 177 bp repeats. While the majority of minichromosomes have this structure, both the VSG-ended chromosomes and the *ingi*-associated chromosomes appear to exist with the 177bp repeat in a single direction. Additionally, the 177bp segment in chromosome 9B is also unidirectional. Interestingly, repeats oriented in one direction are more typically found within the *ingi*-associated chromosomes (6/12 ingi-associated chromosomes vs 3/56 VSG-ended chromosomes) which may suggest differences in how these chromosomes are generated.

## Discussion

We describe here the complete, telomere-to-telomere, genome sequence of the EATRO1125 strain of *T. brucei*, including the entire set of 24 bloodstream expression sites and small chromosomes. This new genome sequence will be an invaluable resource to study the molecular mechanisms regulating antigenic variation in *T. brucei in vivo.* As a proof-of-principle, we used these newly generated sequences to reanalyze public single cell data. We confirmed suppression of the active expression site upon stumpy formation during infection^23^ and showed that both switch mechanisms, gene conversion and transcriptional switch, occur *in vivo*, although with a strong bias for gene conversion within the tissue-resident parasites. Our study also provides new insights on the structure of the small chromosomes that, despite being a known reservoir of VSGs activated early during infection^13,14^, were poorly characterized. We propose a new classification scheme for the small chromosomes based on their structure. We identified 1) subtelomeric array-like chromosomes which do not contain the 177bp repeat, 2) VSG-ended chromosomes which house most of the telomere-adjacent VSG repertoire within the parasite, and 3) *ingi*-associated chromosomes which house additional expression sites. This structural heterogeneity hints at differences in their formation and maintenance in the parasite population as well as possible distinct functional roles that will now need to be further investigated.

The stability of the minichromosomes, and particularly the repertoire of VSGs remains unclear. Several studies have reported minichromosomal markers exhibiting variable stability in the absence of selection within procyclic parasites^17,39,40^, with some markers sustained following years of culture^17^. Sequence-based assessments^9^ of the minichromosomal VSG repertoire of strains maintained in different laboratories revealed these parasites have distinct complements of minichromosomal VSGs, suggesting this repertoire is evolving rapidly. The exhaustive characterization of the minichromosomal repertoire provided here will enable us to robustly track any dynamic changes which may occur over time, particularly during the strong selective bottlenecks like those which occur during infection. One way the repertoire may change may occur during a gene conversion VSG switch: while the previously expressed VSG is often lost, one could speculate that it is occasionally retained through some unknown mechanism within this pool of antigens. This hypothesis may explain why there is such a high percentage of intact VSGs within this repertoire as has been observed previously^9,16^.

We showed that the *ingi* retroposon is adjacent to the 177 bp repeat in 1/3 of the small chromosomes. We hypothesize that an active *ingi* retroposon may facilitate chromosomal recombination events which provide an opportunity to actively generate bloodstream expression site diversity in parasites or to generate additional BESs. This hypothesis is especially appealing given the similarities between *ingi* and LINE elements and the reports that mammalian LINEs can cause chromosomal translocations^41^ and have been modified to promote diversification of antibodies through enhancement of somatic hypermutation^42^. Additionally, in the *Drosophila* male germline, LINEs are suppressed by Argonaute^43^, which has been shown to contain *ingi*-targeting siRNAs in procyclic cells^44^. It is unclear if Argonaute levels differ between the bloodstream-form and procyclic-form lifecycle stages, but some *ingi* transcripts appear higher in the blood stage^38^. Further, it appears that *ingi*-containing small chromosomes are especially dynamic and undergo significant karyotypic changes during culture^17^, which fits with our sequence coverage data. Further investigations into how these chromosomes are formed and evolve overtime will be critical to our understanding of their function within the parasite.

The close proximity of retroelements with antigen-encoding genes has been noted several times^19,20,45,46^, but a functional link has yet to be demonstrated. Aside from *T. brucei*, in *Trypanosoma cruzi* antigen genes are dispersed throughout the genome where they appear to be in close proximity to transposable elements^20,46^. This may be involved in diversification, although the association is currently solely observational. There are other examples in nature of transposable elements being coopted for diversity-generating functions. For example, antibody generation is reliant on DNA recombinase RAG, an ancient DNA transposon modified for VDJ recombination^47^. While most chromosomal instability is generally deleterious, if the parasite has truly coopted transposable elements to alter their antigen reservoir through chromosomal rearrangements, *Trypanosoma brucei* would make a unique model system for studying transposon-based genome remodeling. In particular, since *T. brucei* lacks the machinery for non-homologous end joining^48^, any DNA breaks induced by the transposable elements are likely to be resolved by the homologous recombination machinery and might provide novel insights into these types of events which are rare in mammalian cells.

Overall, we have provided the first complete characterization of the *Trypanosoma brucei* genome. We comprehensively characterized the bloodstream expression sites of the EATRO1125 parasite and used these sequences to interrogate a series of historical observations about expression site selection and regulation during infection previously based upon bulk measurements. Most importantly, we revealed the contents of the small chromosomes in *T. brucei*. This study provides a robust foundation towards understanding how the *T. brucei* parasite modulates its genome to facilitate and sustain antigenic variation for continuous immune evasion.

---

**Supplementary Figure 1.**
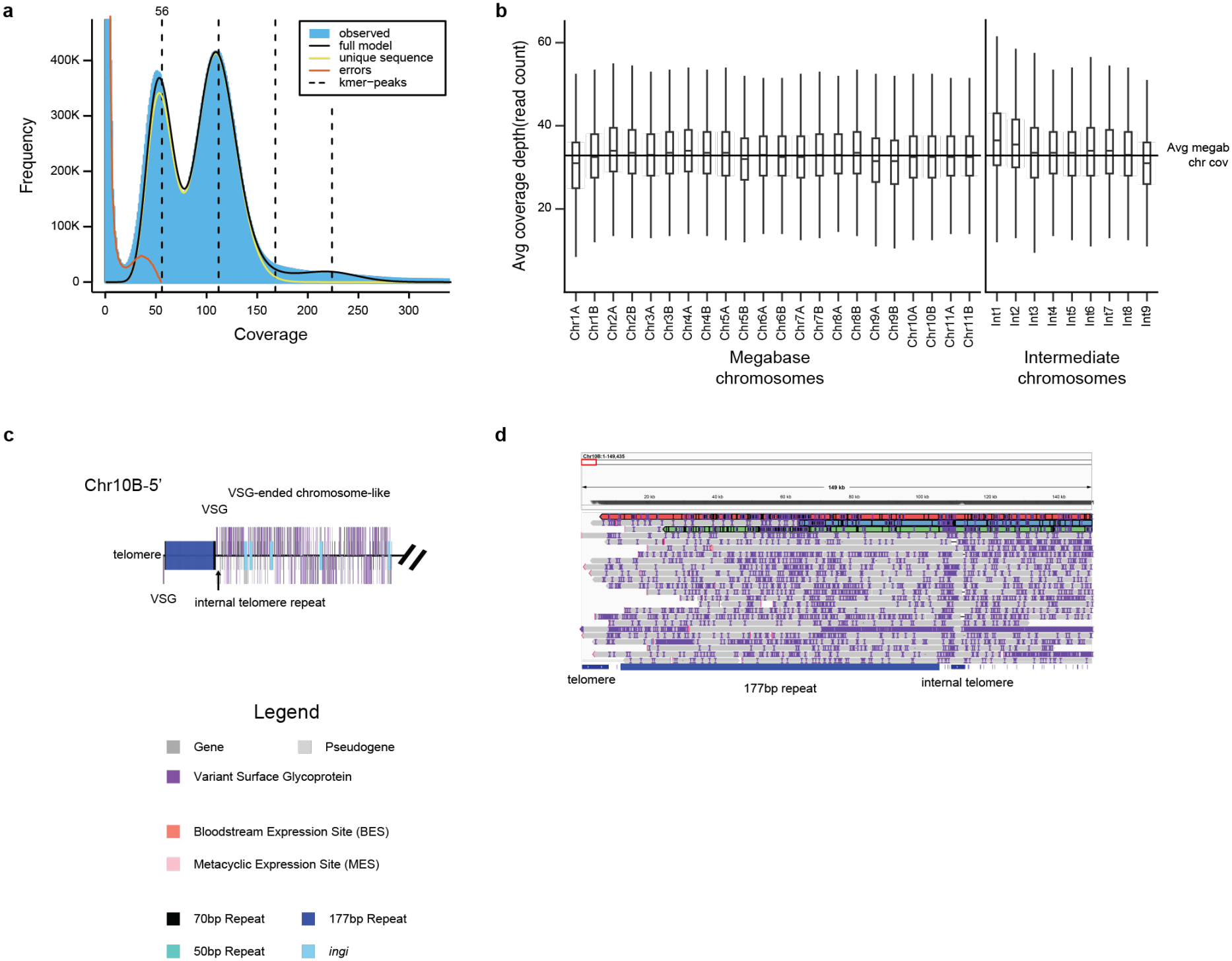
Additional genome validation. A) The GenomeScope K-mer graph of the Illumina sequencing reads for EATRO1125. B) A box-and-whisker plot showing the Illumina read depth for each chromosome. The megabase chromosomes and intermediate chromosomes are illustrated here. The coverage over the minichromosomes is uninformative due to mismapping within the repeat regions. C) A schematic of the 5’ end of Chr10B, which includes a VSG-ended minichromosomal-like region. D) Read alignment to the region depticted in C, The three reads highlighted in red, blue, and green are extend beyond the internal telomeric repeat and into the chromosome 10B. The red read contains the external 5’ telomere, the internal telomeric repeat, and extends into Chr10B.

**Supplementary Figure 2.**
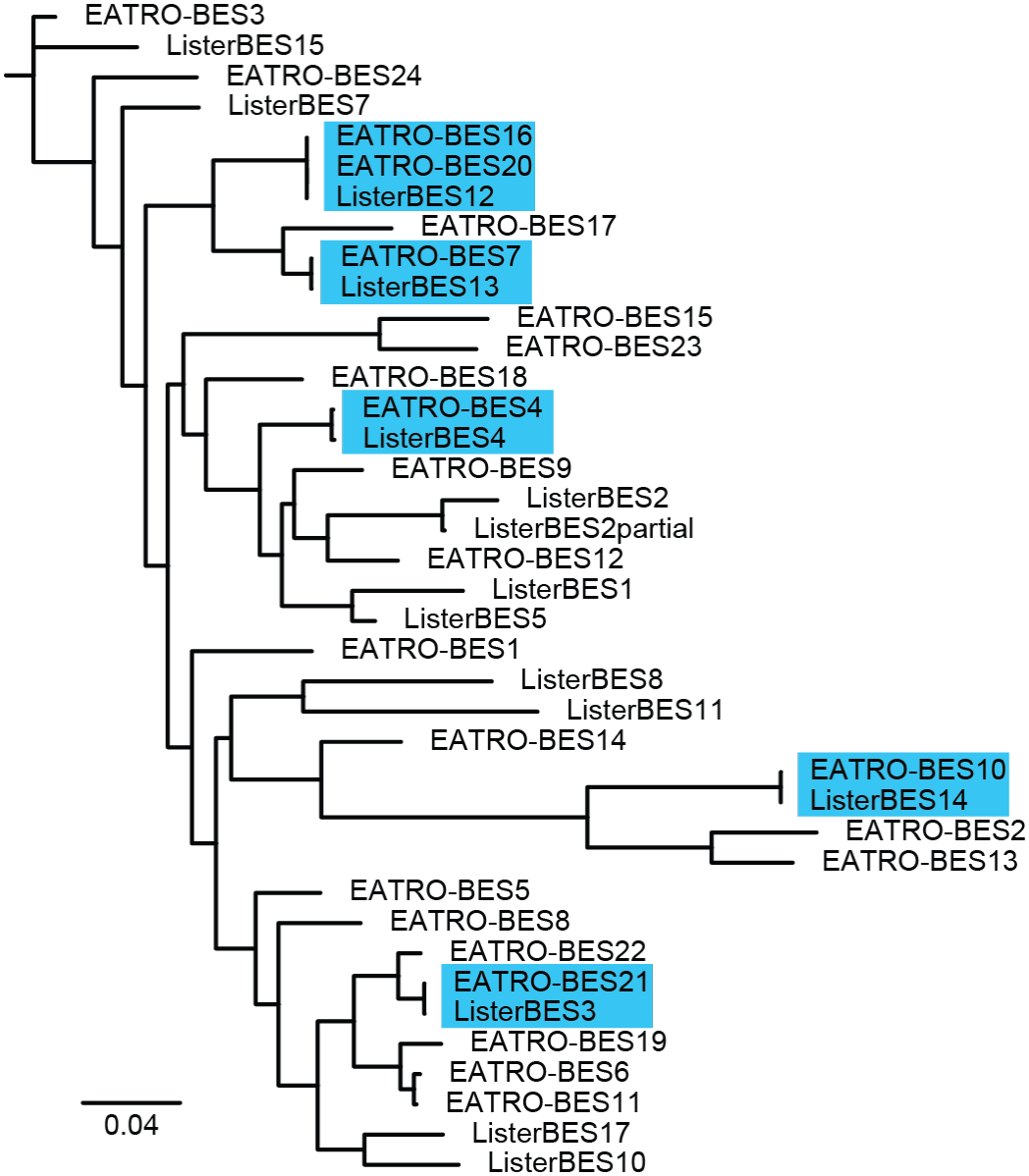
Phylogenetic analysis of EATRO1125 and Lister427 bloodstream expression sites. A generalized time reversible (GTR) model was used to compare the EATRO and Lister BES sequences from the promoter to the 70bp repeat. Five BES sequence pairs, highlighted in blue, are highly similar to one another.

## Materials & Methods

### Parasites

Pleiomorphic EATRO1125 90-13 parasites were maintained in HMI-9 media with 10% heat inactivated FBS and 10% Serum Plus. Parasites did not exceed 5*10^5^ parasites/mL while in culture.

### DNA purification

Approximately 100 million parasites were harvested via centrifugation at 2600xg for 4 minutes. Parasites were washed once with PBS and snap frozen in liquid nitrogen. DNA was extracted with the NEB HMW DNA Extraction Kit for Cells & Blood (NEB T3050S). Cell lysates were shaken at 300rpm for ten minutes during the extraction. Isolated DNA was resuspended in 100uL of Elution Buffer II. DNA was allowed to sit at 37 for 24 hours and another week at 4C before library preparation. An additional 700 uL of Extraction EB was used to dilute DNA. DNA was quantified per Koetsier and Cantor^49^. This DNA was used for ultralong nanopore sequencing.

DNA was additionally extracted using Phenol/Chloroform extraction for PacBio HiFi sequencing.

### DNA sequencing

Approximately 14.5ug of purified DNA was used for Oxford Nanopore sequencing. Libraries were prepared with the ONT Ultra-Long DNA Sequencing Kit V14 (SQK-ULK114). DNA was loaded on two MinION FLO-MIN114 flow cells and reloaded 3 times per the manufacturer’s instructions. MinKNOW software was version 24.11.10. Approximately 10.11 Gb were produced.

Approximately 13 ug was prepared for sequencing for PacBio Revio sequencing using a SMRTbell Express Template Prep Kit 2.0 following the manufacturer’s instructions.

Approximately 500ng of the DNA used for nanopore sequencing was used to generate Illumina sequencing libraries with the NEBNext Ultra II FS DNA Library Prep Kit for Illumina following the manufacturer’s instructions. Resulting reads were quality trimmed to remove Illumina adapters.

### Genome assembly

An initial draft of the genome was assembled with hifiasm^50^ using the following flags: --ont -t 32. The draft assembly produced 500 contigs between both phased haplotigs, which were at various ploidy. Following the removal of 19 duplicate contigs, 18/22 megabase chromosomes were identified directly within the contigs. The remaining 4 were manually scaffolded using partially assembled fragments and polished with at least 3 rounds of a custom pipeline to generate a consensus alignment from the sequencing reads. The assembly contained 7 full length intermediate chromosomes and the remaining two were built from partially assembled fragments as above. There were 57 assembled minichromosomes. Additional minichromosomes were identified within poorly mapping reads and built based upon initial scaffolding of overlapping reads spanning the full length of the minichromosome, yielding an additional 3 minichromosomes. The remaining contigs, identified via BLAST represent extrachromosomal nuclear DNA^26^, maxicircles, and minicircles. No contigs were unidentified.

### Manual chromosome specific scaffolding

#### Chromosome 6A

The initial assembly included a 2.1Mb chromosome with both telomeres and a 1.6Mb fragment with one telomere. Hifiasm was re-run with standard parameters using both HIFI-pacbio data and ulk-nanopore reads. This assembly included 2 copies of chromosome 6 across 5 contigs (h1tg000005l, h1tg000022l, h1tg000037l, h2tg000018l & h1tg000028l). This included an 83kb fragment of the missing chromosomal section which was appended to the final chromosome and included the telomere (from matching 83kb fragments from h2tg000018l & h1tg000037l).

#### Chromosome 9B

The initial assembly included a 4.6Mb chromosome with both telomeres and 2 fragments with one telomere each (2.9Mb and 1.4Mb). These fragments align to the full-length chromosome with a ∼500kb gap which corresponds with 2X the expected coverage indicating this section is also present in the fragmented chromosome. Additionally hifiasm was run with HIFI-pacbio and ulk-nanopore reads included 3 fragments a 4.8Mb chromosome with both telomeres (h1tg000019l) and 2 fragments with a single telomere (h2tg000001l: 3.8Mb & h1tg000001l: 2.7Mb). Ambiguity still exists around the 500kb region again and the organization of the chromosome arms is swapped compared to the nanopore reads alone. The nanopore organization was selected.

#### Chromosome 3B

The initial assembly duplicated the subtelomeric array on Chromosome 3A, as indicated by less than haploid coverage of short Illumina reads. As such, chromosome 3B was rebuilt with a subset of individual overlapping reads with mismatches to the assembled Chromosome 3A. Reads were then mapped against the whole genome and the scaffolded draft. Alignments were used to polish the assembly.

#### Chromosome 2B

The initial assembly collapsed the chromosome ends of Chromosome 2A and 2B, which both hold similar bloodstream expression sites, but have a distinct VSG. The divergent region of chromosome 2B with mismapping reads was appended to a scaffold from overlapping reads identified from EATRO-BES16.

#### Intermediate 5 & 6

The initial assembly generated 4 contigs which included one telomere each. The two expression sites were hybridized into one truncated version which ended within the 70 bp repeats. The 3’ end of intermediate 5 was built from contig h1tg000267l and extended and corrected by the reads which matched the full-length expression site missing in that region. Intermediate 6 was built from a small portion of contig h1tg000267l and the entirety of contig h1tg000396l. There connection between these contigs supported by multiple overlapping reads and these extended into a region which was not assembled. The unassembled portion was ∼100 kb and ended with the telomere.

#### Minichromosomes 57-60

One minichromosome did not assemble but was identified in the specific isolation of minichromosomal ends (see Minichromosomal Cluster Identification) and was built from individual reads. Two additional minichromosomes were built from reads which systematically mis-mapped to the assembled chromosomes after manual inspection. Minichromosomes were built from the longest reads which matches the characteristic pattern of polymorphisms. All assembled contigs were polished 3 times with the mpileup<u>_</u>consensus() algorithm.

### Genome validation

Illumina reads were mapped onto the final genome assembly with HISAT2^51^(2.2.1) with the following flags: -S –no-spliced-alignment. The resulting sam file was converted to a bam file using samtools^52^ view (1.21) following flags: -bS, then sorted with samtools sort. Misassembles within the chromosomes were identified by discrepancies in read coverage.

We assessed genome completeness using BUSCO^27^. 98.1% of the BUSCO genes were identified, with 98.9% of those present twice, further supporting our fully phased assembly (Supp Figure 1C).

### Genome annotation

Housekeeping genes were annotated with Companion^53^ using default settings. Repeats with RepeatMasker^54^ with the following flags: -gff -lib final_repeats.fa. Repeat sequences were identified from the following sources: 29bpRepeat^55^, 70 bp repeat ^2,56^, 50 bpR^4^, 177 bpR^57^, NR element^58^, *ingi*/RIME^2,18^, and SLACS^59^. We used TideHunter^60^ to identify the consensus 70bp repeat and 50bp repeat elements with the following flags: -f 2 -P 100. Additionally, MAFFT^56^ alignment was performed on extracted identified 70 bp repeats across all expression sites to identify the consensus repeat.

For expression site annotation, the 70bp repeats were identified within the expression sites using TideHunter^60^ (1.5.5) using the following flags: -f 2 -P 100. 70bp repeats were identified as those which do not contain 5 consecutive Ts or TTAGGG.

### VSG Reference Curation

Published VSG sequences from Beaver et al.^22^, Berriman et al.^8^, Cross et al.^9^, Müller et al.^12^, Smith et al.^61^, and unpublished VSGs from tryps.rockefeller.edu/Sequences.html (George Cross) were combined to generate a putative comprehensive VSG list. These included both curated^62,63^ and automated genome annotation^53^ and assembled VSGs from mouse infections. Sequences were subsequently filtered by size (≥5000nt) and clustered with cd-hit^64,65^(4.8.1) to remove duplicates with the following commands -c 1.0 -n 8 -d 0 -M 16000 -T 16 -s 0.7. Repeat sequences were then identified with TideHunter^55^(1.5.5) from putative genomic VSG sequences where the following sequences were removed: 1) those where T/A bases were 60% or more of the sequence, those containing 5 or more copies of an identified repeat, or those where there were at least 3 copies of the identified repeat that 60% or more of the sequence. VSG sequences with telomeres detected were trimmed to remove them. Cleaned VSG sequences were combined with ESAG sequences from Hertz-Fowler et al.^2^ then consolidated with cd-hit-est with the following flags: -c 0.8 -n 8 -d 0 -M 16000 -T 16 to identify sequences misidentified as VSGs but more closely resembled ESAGs. A set of non-VSG protein coding sequences (type: CDS) was identified from TriTrypDB-68_TbruceiTREU927 as those with keywords within the description of the GFF parental entry which did not include: “VSG,” “vsg,” “Variant_Surface_Glycoprotein,” “Variant Surface Glycoprotein,” or “variant surface protein.” Those which contained “nvariant” were retained. These sequences were consolidated with cd-hit-est with the following flags: -c 1.0 -n 8 -d 0 -M 16000 -T 16. Putative protein sequences were combined with identified VSGs and clustered with cd-hit-est with the following flags: -c 0.8 -n 8 -d 0 -M 16000 -T 16. Clusters with identified protein coding sequences and VSGs were analyzed and 100 non-VSGs were removed which included retrotransposon hot spot proteins, ESAGs, RIMEs, and additional protein coding sequences.

An additional 150 sequences were removed which were similar to *ingi* and retrotransposon hot spot proteins which were not initially removed. BLAST^66^ was performed on putative VSGs with the following flags: -task “blastn” -outfmt “6 qseqid sseqid pident nident length mismatch gapopen qstart qend qlen sstart send slen evalue bitscore” -num_threads 16 -max_target_seqs 1 -max_hsps 1. Sequences were removed if they had a bitscore greater than 50 and an alignment length to query length ration of 0.3 or greater.

### VSG identification via BLAST

VSG sequences and expression site associated genes (ESAGs) were identified via BLAST^66^. Commonly misidentified sequences such as the 70bp repeats and 177bp repeat satellite DNA were simultaneously identified. From raw read sequences or the final assembled contigs, open reading frames were identified with orfm (0.7.1)^67^. Non-overlapping ORFs and ORFs greater than 1kb were subsequently analyzed. The BLAST database included curated list of VSGs, the ESAGs from Hertz-folwer et al., 70bp repeats, RIMEs, satellite DNA and a RHS gene. BLAST was used to identify ORFs with the following flags: -max_target_seqs 1 -max_hsps 1 -num_threads 16. ORFs were identified when they matched the reference entry if the reference covered at least 80% of the length of the ORF and the evalue was less than 1. For the final assembled contigs, this was repeated iteratively, adding newly identified ORFs to the blast database until there are no additional ORFs identified as matching the database. No new ORFs were identified after 15 iterations for the genome assembly.

### ES-seq-id

Known BES promoter sequences from Hertz-Folwer et al.^2^ and known MES promoter sequences from Kolev et al.^68^, Howick et al.^69^, and Graham and Barry^70^ were identified via BLAST^66^(2.16.0) in raw nanopore reads yielding 4063 reads with the following flags: -num_threads 16. VSG and ESAG genes were identified within these sequences using identify_VSGs.run_the_pipeline() described above. Full length BES-containing reads were identified by containing a BES promoter, ending with a VSG gene, and containing telomere sequence more than 50 copies of TTAGGG, the telomeric repeat, within the terminal 1000 bps of the read. Expression site containing reads oriented in the forward direction denoted as complete, which included at least one segment as matching the 70bp repeat via VSG BLAST identification, were trimmed to isolate the sequence between the final copy of the 70bp repeat and the telomere as the first instance of “TTAGGGTTGAGGGTTAGGG” leaving the terminal VSG sequence. These putative VSG sequences were then clustered with cd-hit-est using the following flags: -c 0.8 -n 5 -d 0 - M 16000 -T 16. The leader of each cluster was identified as primarily corresponding to VSG sequences from George Cross’ database found at tryps.rockefeller.edu/Sequences.html via BLAST with the following flags: -max_target_seqs 1 -max_hsps 1 -num_threads 16. There were 23 distinct BES VSGs identified and 9 MES VSGs with one BES containing the same VSG, Tbb1125VSG-211. These were separated by hand. In total, 607 full length BES reads and 441 full length MES reads were identified. For expression sites with two promoters, reads were included for consolidation if they included at least one promoter and the telomere.

VSG-derived clusters of expression sites were mapped to a selected leader identified as that with the median expression site length from promoter to telomere using minimap2^71^(2.28-r1209) with the following flags: -a --sam-hit-only -t 32. The resulting sam file was converted to a bam file using samtools^52^ view (1.21) following flags: -bS, then sorted with samtools sort and converted to mpileup format with samtools mpileup with the following flags: --min-MQ 60 –excl-flags SUPPLEMENTARY,SECONDARY,QCFAIL,DUP. The leader sequence is corrected using the plurality of reads using the function mpileup<u>_</u>consensus().

There were 9 identified MES sequences containing 9 intact VSGs. This matches the reported VSGs expressed during the metacyclic stage of this EATRO1125^72^ which correspond to VSGs: VSG-385, VSG-393, VSG-1401, VSG-1476, VSG-1654, VSG-4564, VSG-4862, and VSG-4959. Of these, all but two were located in metacyclic expression sites, VSG-1401 and VSG-1476 which are present at 2 copies each, are chromosome internal, and are incomplete VSG fragments as observed by George Cross(TrypsRU).

### Expression site phylogenetic analysis

The Tritrypdb release 68 Lister427 genome was run through ES-seq-id to obtain the expression sites. Lister427 and EATRO1125 expression sites were trimmed to remove the 70bp repeats identified with TideHunter^60^ as above. Trimmed sequences were aligned with MAFFT(v7.407)^73^ using the flags –auto –thread 16. A phylogenetic tree was generated with fastree(2.1.10)^74^ using the flags -nt -gtr -gamma.

### Single cell analysis

Beaver et al single cell data was obtained from NCBI Sequence Read Archive under accession number PRJNA858046.

The EATRO1125 genome was masked. Briefly, the CDS for the protein coding sequences were obtained from the companion annotation. These genes were clustered with the identified VSG and ESAGs for the genome using cd-hit-est with the flags: -c 0.80 -n 8 -d 0 -M 16000 -T 32. Genes were discarded if they clustered with identified VSGs/ESAGs. From each cluster, the longest gene was chosen. If there was a tie, one gene was chosen at random. The coordinates of genes not selected were used to generate a bed file. Bedtools^75^ maskfasta was used to mask the genome with Ns.

Reads were mapped to the EATRO1125 genome with HISAT2^51^(2.2.1) using the following flags: -S --no-spliced-alignment. The resulting sam file was converted to a bam file using samtools^52^ view (1.21) following flags: -bS, then sorted with samtools sort and indexed with samtools index. Reads were counted with htseq-count^76^ (2.0.5) with the following flags: -f bam -t gene -I ID -s no --nonunique none. A count matrix was generated from the results for each cell.

The count matrix was analyzed with custom software in R(4.5.3). Briefly, the multimapping reads were removed from the counts and then cells were normalized to 1 million reads each by cpm(). The fat samples were removed from analysis at this stage and cells with mapped reads less than 50,000 were discarded. The top 500 expressed genes across all remaining cells were selected. One gene annotated as a VSG, EATRO1125_000610700 was removed from the top 500. Those genes were used to generate a principle component analysis with prcomp(). PCs1-20 were used to generate the UMAP with umap().

### Single cell VSG identification

VSG sequences were identified from the genome as above, and FASTAs for all VSGs and VSG fragments greater than 447 nucleotides were generated from the genome assembly. Reads were mapped with salmon^77^(2.12.0). A Salmon index was generated with the VSG fastas against the genome assembly as the decoy using the following flags: -k 31. Salmon was performed on the reads from each cell with the following flags: -l A -p 16. The dominant expressed VSG was determined by the VSG with the most reads. Cells were denoted to express multiple VSGs if there top identified VSGs had between 10 and 40% of the VSG-specific reads, or 38 parasites.

### Single cell ES identification

The genome was masked to remove the ES from Chromosome 2B, EATRO-BES16, and reads were mapped as above in Single cell analysis. Uniquely mapping reads were counted with htseq-count^76^ with the following flags: -f bam -t ES -i attribute -s no --nonunique none. An ES was identified if at least 40 uniquely mapping reads were detected within an ES and as a valid ES if at least 10% of those reads mapped to an ES. There were 13 cells where two ESs fit this criteria and were denotes as multiples.

### Minichromosomal cluster identification

The 177 bp repeat was used to identify minichromosomal reads and half-length minichromosomal reads were identified by containing more than 5 copies of the 177 bp repeat and more than 50 copies of TTAGGG, the telomeric repeat, within the terminal 1000 bps of the read.

Expression site containing reads oriented in the forward direction denoted as complete, which included at least one segment as matching the 70bp repeat via VSG BLAST identification, were trimmed to isolate the sequence between the final copy of the 177bp repeat and the telomere as the first instance of “TTAGGGTTGAGGGTTAGGG” leaving the terminal VSG sequence. These putative VSG sequences were then clustered with cd-hit-est using the following flags: -c 0.8 -n 5 -d 0 -M 16000 -T 16. The leader of each cluster was identified as primarily corresponding to VSG sequences from George Cross’ database found at tryps.rockefeller.edu/Sequences.html via BLAST with the following flags: -max_target_seqs 1 -max_hsps 1 -num_threads 16. This set of chromosomes included minichromosomes and intermediate chromosomes and matched the set of assembled chromosomes.

## Acknowledgements

We would like to thank Janne Grüenebast and Robin Bromley for their help with Oxford Nanopore Technologies sequencing and Jill M. C. Hakim for thoughtful discussion about transposable elements. This work was partially supported by internal funds from the Institute for Genome Sciences at the University of Maryland School of Medicine and NIAID award R01 AI189830 (to MRM).

