## Supplementary figures and images for "A telomere-to-telomere genome of the African Trypanosome provides insight into the small chromosomes critical for antigenic variation"

### Supplemental Figure 1

**a**

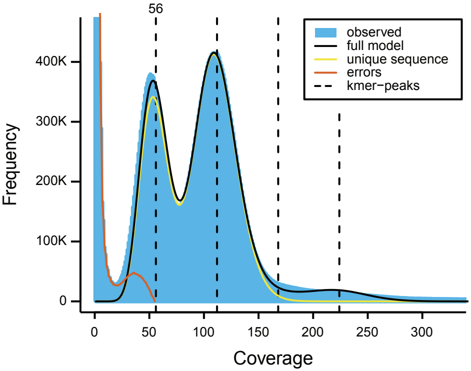


56
observed
full model
unique sequence
errors
kmer−peaks
Frequency
400K
300K
200K
100K
0
0 50 100 150 200 250 300
Coverage


**b**

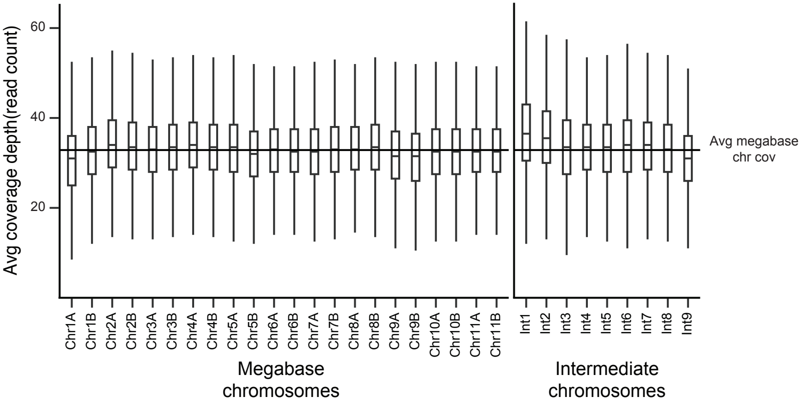


Avg coverage depth(read count)
60
40
20
Avg megabase chr cov
Chr1A Chr1B Chr2A Chr2B Chr3A Chr3B Chr4A Chr4B Chr5A Chr5B Chr6A Chr6B Chr7A Chr7B Chr8A Chr8B Chr9A Chr9B Chr10A Chr10B Chr11A Chr11B
Megabase chromosomes
Int1 Int2 Int3 Int4 Int5 Int6 Int7 Int8 Int9
Intermediate chromosomes


**c**

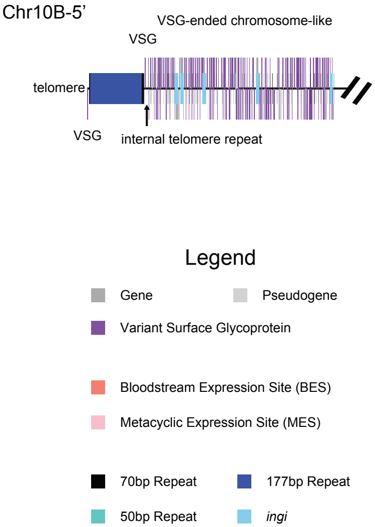


Chr10B-5’
VSG-ended chromosome-like
VSG
telomere
VSG
internal telomere repeat
Legend
Gene
Pseudogene
Variant Surface Glycoprotein
Bloodstream Expression Site (BES)
Metacyclic Expression Site (MES)
70bp Repeat
177bp Repeat
50bp Repeat
*ingi*


**d**

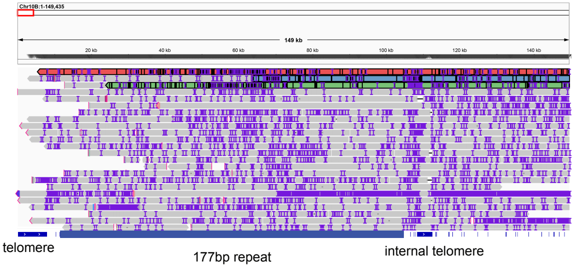


Chr10B:1-149,435
149 kb
20 kb 40 kb 60 kb 80 kb 100 kb 120 kb 140 kb
telomere
177bp repeat
internal telomere

### Supplemental Figure 2

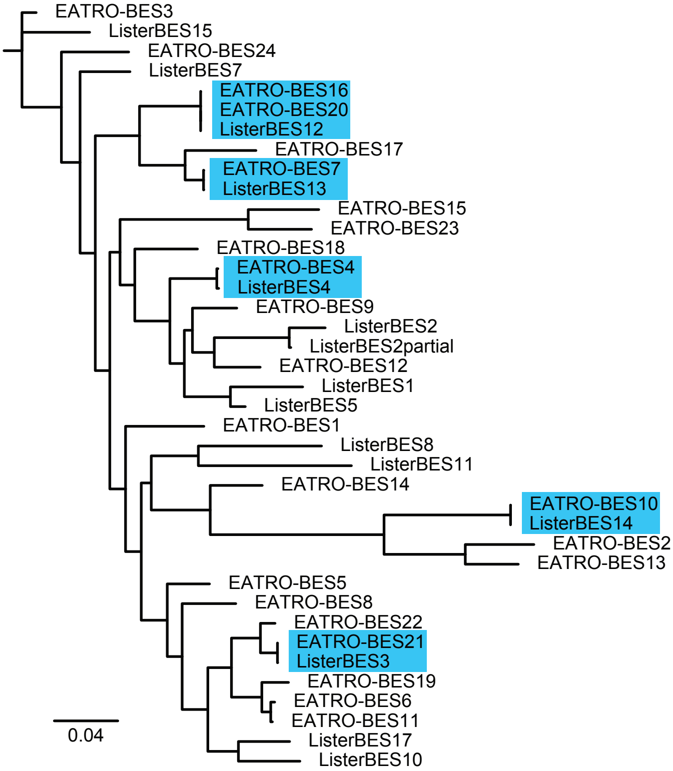

EATRO-BES3
ListerBES15
EATRO-BES24
ListerBES7
EATRO-BES16
EATRO-BES20
ListerBES12
EATRO-BES17
EATRO-BES7
ListerBES13
EATRO-BES15
EATRO-BES23
EATRO-BES18
EATRO-BES4
ListerBES4
EATRO-BES9
ListerBES2
ListerBES2partial
EATRO-BES12
ListerBES1
ListerBES5
EATRO-BES1
ListerBES8
ListerBES11
EATRO-BES14
EATRO-BES10
ListerBES14
EATRO-BES2
EATRO-BES13
EATRO-BES5
EATRO-BES8
EATRO-BES22
EATRO-BES21
ListerBES3
EATRO-BES19
EATRO-BES6
EATRO-BES11
ListerBES17
ListerBES10
0.04
